# A high-coverage *Treponema pallidum* genome from 17th century Norway reveals the first case of bejel in historical Europe

**DOI:** 10.64898/2026.12.14.773917

**Authors:** Marta Pla-Díaz, Åshild J. Vågene, Sean D. Denham, Axel Christophersen, Natasha Arora, Fernando González-Candelas, M. Thomas P. Gilbert, Verena J. Schuenemann, Kerttu Majander

## Abstract

Bejel and yaws, two forms of endemic treponematosis closely related to syphilis, collectively represented a major public-health problem before the introduction of modern antibiotic treatment^1,2^. The clinical importance of bejel derives from its potential progression to chronic disease. Early mucosal and cutaneous lesions can be followed by osseous involvement, persistent pain, cortical thickening and deformity^1,3–7^. Historically, bejel did not represent merely a temporary infection, but a potentially disabling disease with lifelong effects on health and physical appearance. Most of the visible marks of treponemal infection in the archaeological record are still ascribed to syphilis, yet palaeopathological distinctions between the endemic treponematoses and venereal syphilis are often unreliable^8,9^. Out of the few cases in Europe so far studied with molecular methods, none have been confirmed to carry *T. pallidum* subsp. *endemicum* (TEN). Here, we present a high-coverage (38-fold) genome of a treponemal pathogen closely related to modern bejel-causing strains, from 16-17th century human remains from Vår Frue Kirke, Norway. The high quality of this genome allows its usage for in-depth analyses, and provides an unprecedented early modern addition to the most sparsely represented subspecies in the *T. pallidum* family. Our findings confirm the early presence of bejel in Scandinavia, provide new evidence of the high diversity of treponemal diseases in historical Europe and increase understanding of the physical bone pathologies associated with endemic treponematoses in the pre-antibiotic era.

**Lay Summary:** The first high-quality ancient bejel genome from a European context was recovered in Trondheim, Norway, dating to the 16th-17th century. This finding confirms the presence of bejel in early modern Scandinavia and highlights the limitations of diagnosing treponemal diseases based solely on bone lesions.

## Background and objectives

Bejel, sometimes called ‘endemic syphilis’, is a chronic infection caused by *Treponema pallidum* subsp. *endemicum* (TEN). It is one of three endemic treponematoses, together with yaws, caused by *T. pallidum* subsp. *pertenue* (TPE), and pinta, caused by *Treponema carateum*. These organisms are all closely related to *T. pallidum* subsp. *pallidum* (TPA), the causative agent of venereal syphilis. Although the four diseases differ in their epidemiology, geographical distribution and clinical manifestations, the antigens produced in all the treponemal infections are so similar to each other that conventional serological methods cannot reliably distinguish between them^1,2,8^. Bejel, along with yaws and pinta, is traditionally regarded as a non-venereal infection. Transmission occurs primarily through direct contact with infectious skin or mucosal lesions. Close household contact is particularly important, explaining the predominance of infection among children. Sharing drinking vessels and eating utensils has also historically been implicated, although direct contact with infectious lesions is considered the principal mechanism^1,2^.

Traditionally, bejel is known as an endemic disease in parts of the Middle East, North Africa and the Sahel, particularly among rural and nomadic populations living in arid and semi-arid environments^1,2,10^. Although large-scale penicillin campaigns during the twentieth century have markedly reduced its prevalence, the contemporary epidemiology of bejel remains poorly defined, and its endemic extent or ecological niche throughout historical Europe is even less known^1,11^. Clinically, bejel infection may progress from mucocutaneous disease to chronic osseous and destructive manifestations, potentially visible also in ancient remains^3,6,12–14^. Distinguishing between the endemic forms of treponematoses and venereal syphilis is, however, extremely challenging^10,15,16^, and many cases in the archaeological record reported as syphilis may actually represent other treponemal diseases^4,12,17,18^. While molecular evidence for the pathogens responsible for syphilis and yaws has been recovered from archaeological remains^11,19,20^, this is not the case for bejel. To date, no osteologically identified treponemal cases have been attributed to TEN, thus leaving a gap in our understanding of past treponemal genomic diversity.

Old preconceptions have often limited the interpretations made about treponemal infections in the historical remains, and their potential causative agents. Many early studies associate the non-sexually transmitted “endemic syphilis” with the rural communities^1,8,21–23^, whereas venereal syphilis is seen as the result of urban and promiscuous lifestyles^24–26^. Furthermore, some subspecies are disregarded by default, under the assumption that their distribution in the past reflected the modern situation^12^. Several recent studies based on genomic sequencing have, however, revealed modern-day bejel in epidemiological settings that differ from the traditional disease description^27–29^. Similarly, it has become evident from both the previous molecular investigations, and the present study, that all subspecies known today could cause the pathognomonic lesions observed in the archaeological remains, regardless of the social or geographical attributes^11,19^. It is exceedingly clear that all treponematoses are opportunistic infections that can readily adjust their transmission routes and manifestations to various different circumstances, and thus obscure the attempts for diagnosing them correctly^28–30^. Furthermore, modern genomic studies have detected exchanged genetic regions between the present-day subspecies, suggesting that recombination that happened along their common past is one of the drivers of treponemal evolution, and indicating that at the time, the diverged subspecies were able to infect common hosts^20,31,32^. Since bejel and yaws are presently largely restricted to separate geographical niches, coinfections are rare, and have only recently been proven from a modern medical case^33^. Indeed, the absence of endemic treponematoses today likely reflects the host behaviour and societal changes, such as improved hygiene and living conditions throughout Europe and the eradication programmes towards the end of the 20th century, rather than fundamental differences between the treponemal pathogens. Bejel is therefore a relevant model for studying pathogen adaptation, transmission ecology and the evolution of human treponemal infections.

In this study, we reconstruct the first ancient TEN genome from Europe (38x mean coverage), obtained from 16-17th century Norway. To establish its evolutionary relationship to previously published modern and ancient *T. pallidum* genomes, phylogenetic analyses were performed both before and after the exclusion of previously identified recombinant and hypervariable genes. Comparative genomic analyses further aim to characterize its genetic variation relative to other TEN strains, identify mutations of potential functional relevance and examine nucleotide variation within and between the three *T. pallidum* subspecies. The recovery of this genome provides new insights into the genomic diversity of bejel and expands our knowledge of the diversity and geographical distribution of treponemal pathogens in historical Europe.

## Methodology

The sample VFK1 stems from the 1996 archaeological excavation site at Vår Frue Kirke, Trondheim, Norway^34^. A molar tooth was sampled for pathogen analyses, informed by marks of caries sicca on the skull of the individual, indicating a treponemal infection. The radiocarbon dating together with terminus *ante quem* of the cemetery area in 1681 suggest the individual dates to the 17th century (see Supplementary Table S1). The DNA for the pathogen screening was extracted and turned into single-end, non-UDG-treated DNA libraries at the clean room facilities of Globe Institute, University of Copenhagen, Denmark, sequenced at Novogene Europe (eu.novogene.com), and screened for treponemal sequences. The subsequent preparation of the double-stranded, non-UDG-treated libraries from the same extract, and a species-specific enrichment for *T. pallidum* with a custom kit from Twist Bioscience (www.twistbioscience.com) took place at the aDNA facilities of University of Zurich (IEM). The data was sequenced at the University of Zurich (FGCZ), on an Illumina NextSeq2000 platform. Sequencing data from the two captured libraries generated for VFK1 were processed using nf-core/eager2 pipeline (v2.5.0)^35^ and mapped against the *T. pallidum* subsp. *endemicum* BosniaA reference genome (NZ_CP007548.1). The consensus genome was reconstructed using MultiVCFAnalyzer (v0.85.2)^36^, retaining positions with a minimum genotyping quality of 37, a sequencing depth of 4x, and an allele frequency of 90%. VFK1 was incorporated into a comparative genomic dataset comprising 87 genomes, including 53 TPA, 21 TPE, 9 TEN (including VFK1), and four ancient genomes representing distinct sister lineages. Maximum-likelihood phylogenetic trees were reconstructed using IQ-TREE 2 (v2.3.6)^37^, with and without the exclusion of previously identified recombinant and hypervariable genes and the 16S and 23S rRNA genes^38^. SNP differences within subspecies and fixed differences between subspecies and ancient sister lineages were calculated. Pairwise SNP differences between VFK1 and the remaining TEN genomes, the genomic distribution of SNPs within TEN, and the presence of macrolide resistance-associated mutations in VFK1 were also assessed. Human mitochondrial haplogroup was determined for the sample VFK1 with Mixemt v0.1^39^. For further details, see Supplementary Text S1. Detailed descriptions of genome reconstruction, dataset composition, filtering criteria, and phylogenetic and comparative genomic analyses are provided in the Supplementary Table S2. Mitochondrial haplogroup assessment and comparisons with previously published data^40^ are detailed in Supplementary text S2 and S3, respectively.

## Results

### Treponemal disease at Vår Frue Kirke (Our Lady’s Church)

Although few bioarchaeological analyses have been conducted on the human remains from the site, individual VFK1 was considered to have pathologies consistent with a treponemal infection (Fig. 1). The marks of *caries sicca* on the skull of the VFK1 were considered to have likely resulted from the tertiary stage of venereal syphilis (Fig. 1, Supplementary Fig1)^41^. A sample from a molar of the individual was taken for ancient pathogen DNA analysis and processed at the University of Copenhagen’s Globe Institute Ancient DNA Laboratory.

**Fig. 1.**
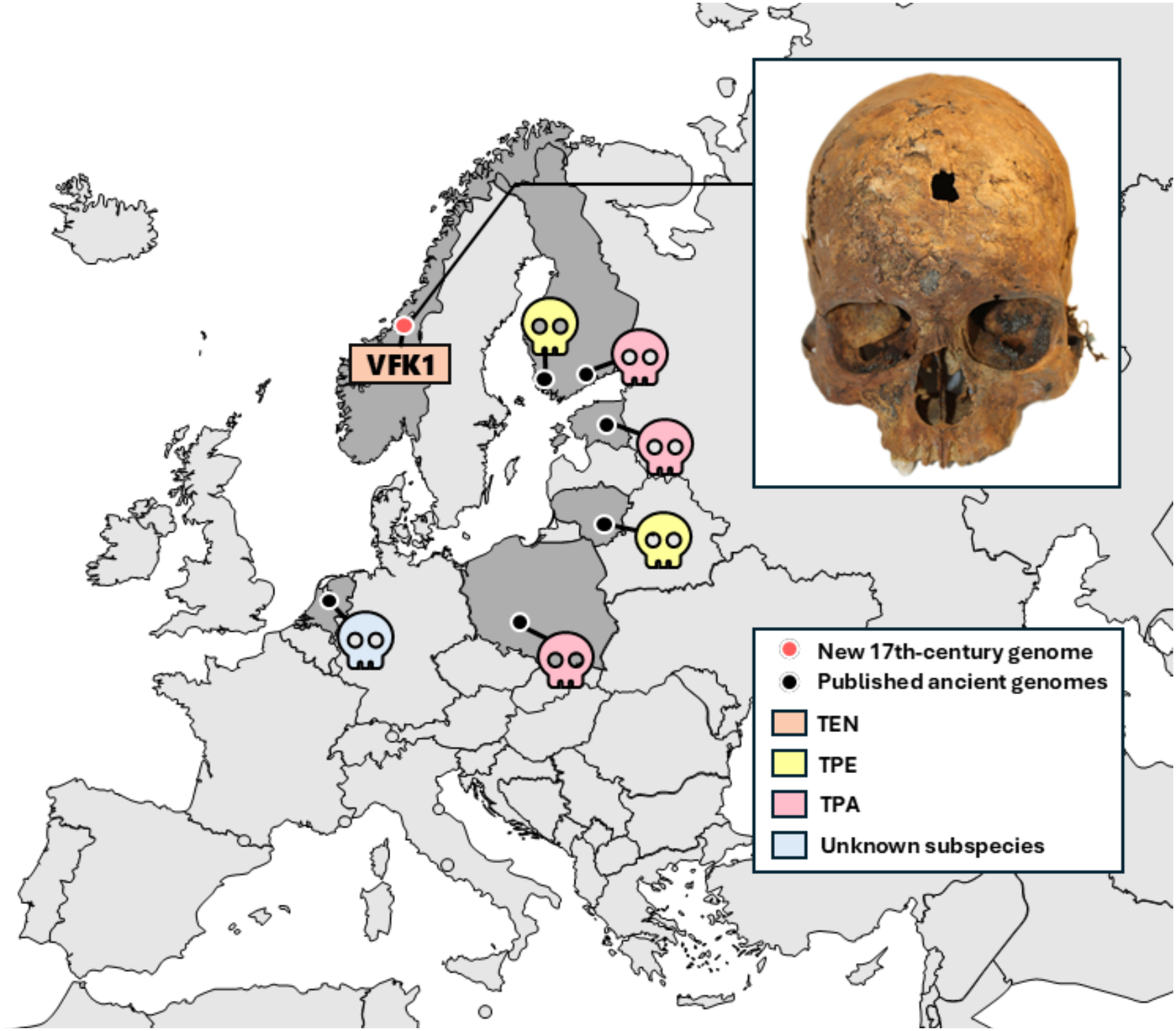
The map shows the geographical origin of the newly reconstructed TEN genome (VFK1) alongside previously published ancient *T. pallidum* genomes from Europe^11,19,20^. VFK1 was recovered from a molar tooth of individual N-175036, excavated in 1996 at the Vår Frue Kirke cemetery in Trondheim, Norway. The photograph shows the skeletal remains of this individual, who exhibited lesions consistent with prolonged treponemal infection, including cranial lesions. The European base map was created using MapChart (CC BY-SA 4.0), and the skull icons were adapted from Wikimedia Commons (CC0 1.0). Photo copyright: Åshild Vågene and NTNU University Museum.

### Pathogen screening

The initial single-stranded DNA library generated from the VFK1 individual was screened for traces of pathogen DNA using MALT^42^. Visual inspection of the MALT rma6 output file in MEGAN^43^ showed 5344 reads assigned to the broader *Treponema* genus node and an additional *4106* reads assigned to the strain specific *T. pallidum subsp. pallidum str. Sea 81-4* node. Thus, VFK1 was determined to be positive for treponemal DNA, qualifying it for further species-specific target enrichment at the whole genome level.

### Genomic characterization and phylogenetic analysis of VFK1

Paired-end high-throughput Illumina sequencing of the two enriched DNA libraries of VFK1 yielded 59,976,722 and 52,368,149 reads, respectively. Following processing of the raw sequencing data using the nf-core/eager2 pipeline (see Methods), the reconstructed VFK1 genome exhibited 98.4% genome coverage relative to the TEN reference genome (BosniaA), with a mean sequencing depth of 38.1× (Fig. 2, Supplementary Table S3). Analysis of the regions with missing data in the reconstructed VFK1 genome showed that only *tp0316* and both copies of the 16S and 23S rRNA genes were completely missing. Inspection of the BAM files prior to mapping quality filtering showed that all these genes were covered by sequencing reads in both libraries, but none of these reads passed the mapping quality threshold of 37. Overall, no evidence of missing genes relative to BosniaA reference genome was found in the unfiltered BAM files, whereas a total of 46 SNPs were identified compared to the reference genome. Additionally, a manual examination of the BAM files using IGV v2.16.0 supported the authenticity of all identified SNPs and revealed no evidence of either of the two known macrolide resistance-associated mutations (A2058G and A2059G) in the *23S* rRNA genes. The human mitochondrial DNA recovered from VFK1 was assigned to haplogroup K1c2 (see Supplementary Text S2 for details).

**Fig. 2.**
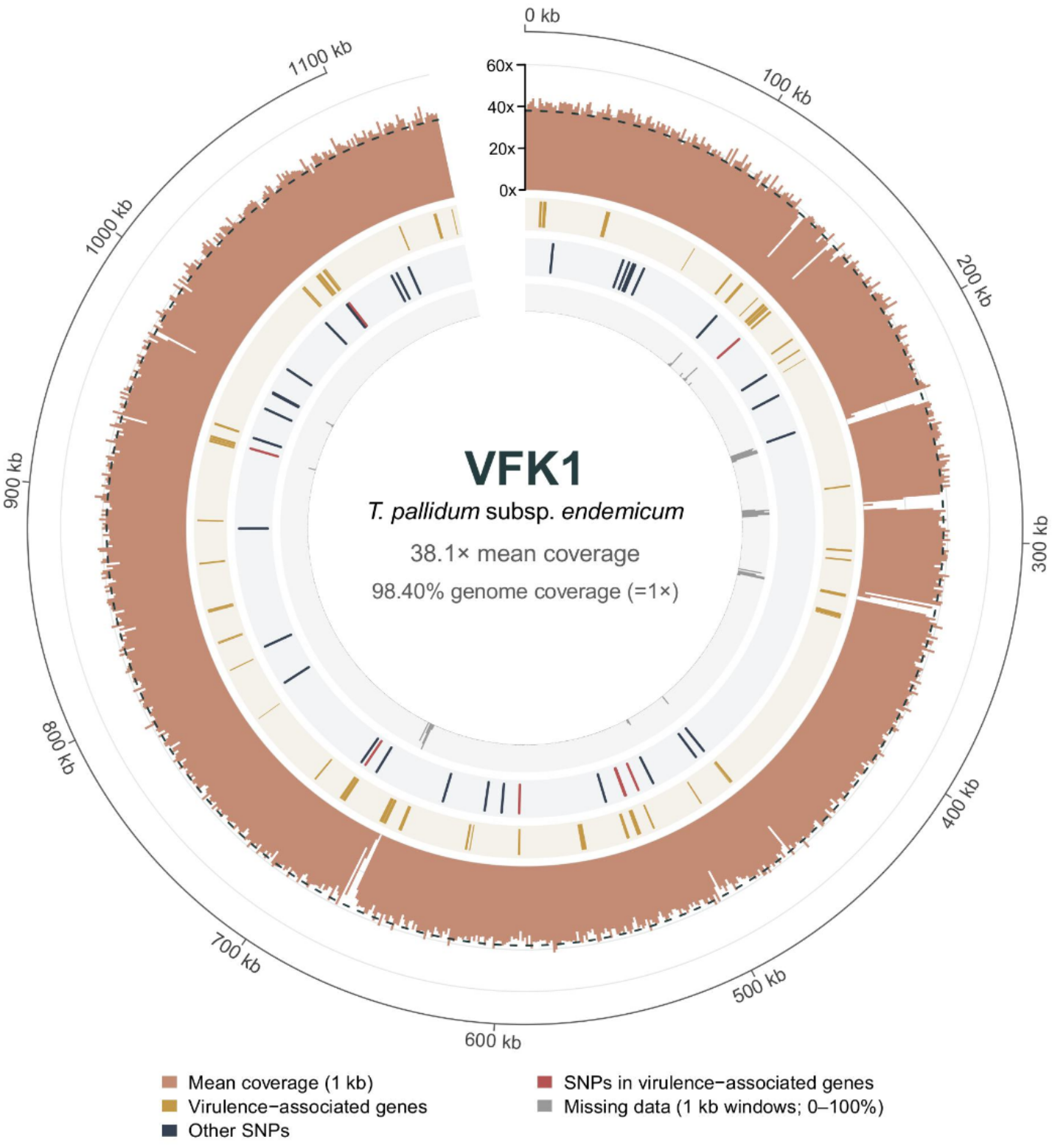
Circular genome coverage of VFK1. Sequencing depth is shown in 1 kb windows relative to the BosniaA reference genome. Gold segments indicate previously described virulence-associated genes^11^. The positions of the 46 SNPs identified relative to BosniaA are shown in black, with the 11 SNPs located in virulence-associated genes highlighted in red. The proportion of missing data in the genome is shown in 1 kb windows. The plot was generated using the R package circlize.

The consensus sequence obtained for VFK1 was incorporated into a comparative genomic dataset comprising a total of 87 genomes representing the three subspecies of *T. pallidum*. The resulting genomic alignment contained 4565 SNPs. After exclusion of recombinant and hypervariable genes, as well as the 16S and 23S rRNA genes, the resulting alignment contained 3283 SNPs.

The analysis of SNPs identified within each *T. pallidum* subspecies revealed the lowest number of SNPs in TEN (619 SNPs), followed by TPE (1051 SNPs) and TPA (1258 SNPs), although the number of genomes analysed differed for each subspecies (Supplementary Table S4). The exclusion of previously identified recombinant genes (Supplementary Table S4), hypervariable regions and 16S and 23S rRNA genes resulted in a greater proportional reduction in the number of SNPs within TEN (240 remaining SNPs; 61.2%) than within TPA (781 SNPs; 37.9%) or TPE (741 SNPs; 29.5%).

Comparisons among subspecies revealed 375 nucleotide differences between TEN and TPE, 846 between TPA and TPE, and 901 between TEN and TPA (Table 1). After the exclusion of these regions, the greatest proportional reduction was observed between TEN and TPE (238 remaining SNPs; 36.5%), followed by TEN and TPA (750 SNPs; 16.8%) and TPA and TPE (726 SNPs; 14.2%) (Table 2). Comparisons between TEN and the ancient American genomes representing distinct lineages outside the three established *T. pallidum* subspecies (GAP009, JUC013 and MXV001) revealed 962, 130 and 800 SNPs, respectively. After the exclusion of these regions, the number of SNPs decreased to 854 (11.2%), 123 (5.4%) and 666 (16.8%), respectively. However, the low number of SNP differences observed for JUC013 should be interpreted with caution due to the high proportion of missing data in this genome.

**Table 1.** Number of SNPS between *T. pallidum* subspecies and ancient sister lineages based on the full genome alignment. Missing data and alignment gaps were excluded. GAP009 and JUC013 represent sister lineages to TPA, whereas MXV001 represents a sister lineage to the TPE/TEN clade. The colour gradient from light to dark green indicates an increasing number of SNPs.

|  | TPA | TPE | TEN | GAP009 | JUC013 | MXV001 |
|---|---|---|---|---|---|---|
| TPA | 0 | 846 | 901 | 722 | 114 | 1009 |
| TPE | 846 | 0 | 375 | 1056 | 129 | 812 |
| TEN | 901 | 375 | 0 | 962 | 130 | 800 |
| GAP009 | 722 | 1056 | 962 | 0 | 50 | 1180 |
| JUC013 | 114 | 129 | 130 | 50 | 0 | 204 |
| MXV001 | 1009 | 812 | 800 | 1180 | 204 | 0 |

**Table 2.** Number of SNPS between *T. pallidum* subspecies and ancient sister lineages after the exclusion of previously identified recombinant genes, hypervariable regions and 16S and 23S rRNA genes. Missing data and alignment gaps were excluded. GAP009 and JUC013 represent sister lineages to TPA, whereas MXV001 represents a sister lineage to the TPE/TEN clade. The colour gradient from light to dark green indicates an increasing number of SNPs.

|  | TPA | TPE | TEN | GAP009 | JUC013 | MXV001 |
|---|---|---|---|---|---|---|
| TPA | 0 | 726 | 750 | 602 | 99 | 920 |
| TPE | 726 | 0 | 238 | 886 | 124 | 676 |
| TEN | 750 | 238 | 0 | 854 | 123 | 666 |
| GAP009 | 602 | 886 | 854 | 0 | 45 | 1037 |
| JUC013 | 99 | 124 | 123 | 45 | 0 | 190 |
| MXV001 | 920 | 676 | 666 | 1037 | 190 | 0 |

Focusing on VFK1, 43 of the 46 SNPs identified relative to the BosniaA reference genome were shared with at least one other TEN strain, two were unique to VFK1 and one was potentially unique due to missing nucleotide data in DFU001 (Supplementary Table S5). Of the 46 SNPs, 42 were located in genic regions and four in intergenic regions, with 12 occurring in previously reported recombinant genes and 11 in virulence-associated genes, eight of which belonged to both categories. The distribution of SNPs across the ten TEN genomes, together with their genomic positions and corresponding gene annotations, is detailed in Supplementary Table S5.

Pairwise comparisons between VFK1 and the other TEN genomes (Supplementary Table S6) revealed the lowest numbers of SNP differences with strains IraqB and the Cuban genome C77 (44 SNPs each), followed by BosniaA (46 SNPs). However, the number of SNP differences between VFK1 and C77 may be underestimated, as C77 had the highest proportion of missing data (18.31%) among the TEN genomes analysed. The four modern Japanese strains differed from VFK1 by 87-103 SNPs, while DFU001 and C279 differed by 108 and 338 SNPs, respectively (Supplementary Table S6). Of the 619 SNPs identified within TEN, 570 were located in genic regions and 49 in intergenic regions. A total of 96 SNPs were located in previously reported recombinant genes and 75 in virulence-associated genes, with 65 SNPs occurring in genes belonging to both categories (Supplementary Table S7).

Maximum-likelihood phylogenetic trees were reconstructed using the full SNP alignment and the alignment obtained after excluding previously identified recombinant genes, hypervariable regions and 16S and 23S rRNA genes (Fig. 3). In the tree based on the full SNP alignment (Fig. 2A), VFK1 formed a well-supported monophyletic clade with the modern TEN strains BosniaA and IraqB (100% bootstrap support), whereas C77, C279 and the four Japanese strains formed a separate clade (100% bootstrap support). The ancient genome DFU001 was placed basal to all other TEN genomes. After the exclusion of non-vertically inherited genes (Fig. 3B), VFK1 no longer clustered in a separate clade together with BosniaA and IraqB but instead occupied a basal position relative to all modern TEN strains, which formed a monophyletic group with high bootstrap support (95%), despite the extremely short internal branch. Within this clade, BosniaA and IraqB remained grouped together (100% bootstrap support), whereas C77, C279 and the four Japanese strains formed a separate monophyletic clade (90% bootstrap support). The previously published ancient genome DFU001 remained basal to all other TEN strains.

**Fig. 3.**
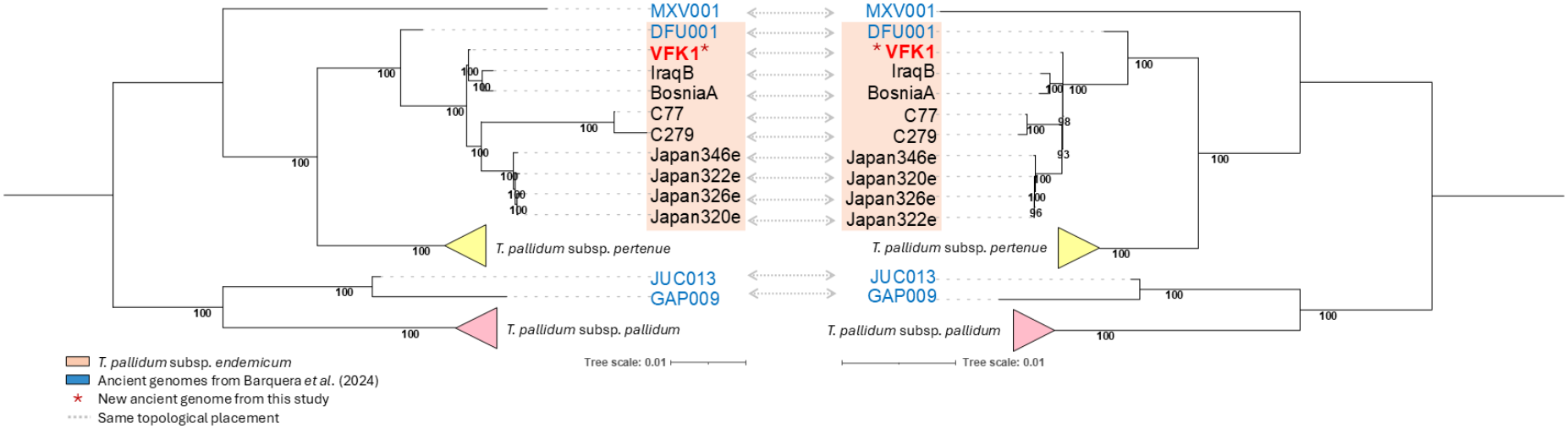
Maximum-likelihood phylogenetic trees inferred from (A) the full SNP alignment comprising 4565 SNPs and (B) the SNP alignment after exclusion of recombinant and hypervariable genes, as well as the 16S and 23S rRNA genes, comprising 3283 SNPs. Both trees were reconstructed using the GTR+G+ASC substitution model with 1000 bootstrap replicates. Given the focus of this study on TEN, the TPA and TPE clades were collapsed, including the previously published ancient European genomes. Ancient genomes published with sufficient sequencing coverage, belonging to TEN (DFU001) or representing distinct sister lineages (GAP009, JUC013 and MXV001)^44^, are labelled in blue. The complete phylogenetic trees without collapsed clades are provided in Supplementary Figs. S2-3.

## Discussion

### Bejel in historical Europe

Geographically, bejel has been associated with arid and semi-arid regions of the Middle East, North Africa and the Sahel, where its transmission has been linked to overcrowding, poor hygiene and prolonged close contact facilitating its spread^2,45^. Unlike venereal syphilis, bejel infection predominantly occurs during childhood through non-sexual contact with infectious mucocutaneous lesions. Among socioeconomically disadvantaged rural populations, bejel still contributes significantly to childhood morbidity and disability^1,2^. The same could be true for the early modern societies in Europe, especially in countries that were geographically isolated and suffered socioeconomic downturns in the form of wars, epidemics, famines, or regressing climate and loss of productive trade. Several medical and academic sources from the 18th century onwards mention endemic syphilis, with various names depending on the region (Sibbens, button scurvy, Morbus Gallicus, and Saltfluss, to mention a few)^46–48^, and its burden to the population, with occasional especially aggressive outbreaks. Many studies also mark that whereas sexually transmitted syphilis is considered primarily an urban affliction and often associated with prostitution, the endemic syphilis, e.g. yaws- or bejel-like, non-sexual infections predominantly afflict the rural villages with rudimentary healthcare and substandard living conditions, and the two are clearly distinct in symptoms and etiology^1,12,21–23,26^. The global prevalence of endemic treponematoses is difficult to establish even concerning more recent history, because older epidemiological studies generally relied on serological methods that could not distinguish bejel from other treponemal infections^2,49^. Nevertheless, surveys conducted in historically endemic regions demonstrated substantial levels of treponemal infection, including high seroprevalence among children and young people^50,51^. It is plausible that historical European populations suffered a similar burden of endemic treponematoses prior to the availability of effective treatment.

In their analysis from 1986, Anderson, Arcini and colleagues analysed possible endemic syphilis cases in 16th century Trondheim, Norway^52^. They summarised the regrettable economic conditions at the time, and stated that, though having been a thriving center for trade and pilgrimage throughout the Middle Ages, by the late 1300’s Trondheim and its rural surroundings had been severely tested by restrictions to trade, as well as several epidemics of infectious diseases, such as plague and smallpox^52,53^. Poverty, together with low hygienic standards and close living conditions, would also have propagated the increase of endemic syphilis in the area. Osteologic evidence in their report of three skeletons from the Fransiscan church appears to support this view, although distinguishing venereal syphilis from the endemic treponematoses, either osteologically or according to the geographical distribution, is largely considered unreliable^8,9,54,55^. In contrast, the individual VFK1, whose remains yielded the high-coverage TEN genome in the present study, was preliminarily reported to have likely suffered from venereal syphilis. This diagnosis is understandable, considering that a virulent form of venereal syphilis had been introduced to Bergen (then-capital of Norway) from the Netherlands around 1518, and had by the 16th century become a notable public menace. The sources also mention “radesyke”, or the “evil disease”, especially from the 18th century on. The reports are contradictory on whether this was a form of endemic treponematosis, or a result of a later wave of the sexually transmitted syphilis^21,56–58^, but it was considered serious enough of a threat to public health that specialized hospitals in Norway were established for its treatment^53^.

### Osteological vs. genetic evidence

In the VFK1 individual, the osteological lesions apparent in the skull (*caries sicca*) were mentioned as likely lesions of tertiary syphilis^59^. The skeletons from the Trondheim Fransiscan church (not here genetically analysed), instead, had substantial involvement of tibiae and light marks of infection in the ulnae, yet their skulls were intact, making an endemic syphilis a more likely paleopathological diagnosis^52^. For these cases studied by Anderson and Arcini, further remarks were made of the lack of dental dysmorphia, and the inconsistency of a juvenile individual’s age and symptomatic bone alterations for either congenital or acquired syphilis^52^. Though some variation in the diagnoses of treponemal cases at large may be attributed to various different professionals studying these ancient remains, genomic evidence in the present study underlines the difficulty of diagnosis made solely based on osteological criteria, despite careful consideration of the bone pathologies: where venereal syphilis was considered the most likely culprit of the Var Frue Kirke individual’s treponemal condition, the causative agent behind the infection was, in fact, *T. pallidum* subsp. *endemicum*, most closely related to the modern bejel-causing strains. As recent medical cases testify, both manifestations and the method of transmission of these diseases are occasionally interchangeable, and readily use any ecological or immunological environment made available to them by their human host^28–30^.

### Insights into *Treponema pallidum* evolution

The traditional distinction between the treponemal diseases as “non-venereal” and “venereal” infections has been questioned, particularly through research studies demonstrating the presence of . molecularly confirmed *T. pallidum* subsp. *endemicum* infections in contemporary sexual networks. These cases demonstrate that bejel is capable of transmission outside the epidemiological circumstances traditionally associated with it^27–29^. Despite their remarkable genomic similarity, the three *T. pallidum* subspecies exhibit distinct, albeit overlapping, epidemiological patterns. How these differences emerged over the course of treponemal evolution, and when and where the different lineages diversified, remain subjects of debate^1,9,60,61^. Some hypotheses propose that changes in environmental conditions as well as the population density and behavior of the human host have major influences on clinical expressions and disease phenotypes, and have led to the divergence of the modern-day treponemal subspecies from an ancestral, possibly globally present pathogen. On the other hand, the possibility of a rapid spread prompted by contact with the Americas also remains a feasible explanation. In the light of recent findings, it seems clear that the distribution of treponemal subspecies is not fundamentally limited by any barriers based on geography or adaptability. The fact that the present-day bejel mainly resides in arid desert environments is probably the result of the human host behavior that still provides the infection with easy transmission routes in particular contexts, while its absence in modern-day Europe mostly reflects the improvements in living conditions and access to readily available antibiotic treatment.

Once considered unfeasible, ancient-DNA research has been shown capable of resolving questions about the treponemal evolutionary history and reconstructing past strains that are no longer present. Recently, genetic evidence of thousands of years old treponemal cases have been reported from Brazil and Bogota^62,63^, and several diverse strains of treponemes have been confirmed to have circulated in the pre-Columbian South-America^44^, some representing sister clades outside of the present-day diversity. Early relatives to the bejel clade, one basal to all of the bejel lineages (DFU001) and another ancestral to both bejel and yaws (MXV001) were recovered by Barquera and colleagues in 2024^44^ and showcase a spread over several South American locations. Even more bejel-like pathogens were reported in the same year from the Brazilian collection Jabuticabeira II^62^. However, the high-coverage data was found to be compromised and the low-coverage data too sparse for making reliable distinction of subspecies and for placing the strains in a phylogeny (see Supplementary Text S3 for details). Together, these findings indicate that human-infecting treponemal diseases were present in the Americas long before European contact, and suggest that endemic *T. pallidum* can thrive outside the climates and geographical niches they mainly occupy today. However, the historical connection between the American and European treponematoses cannot be resolved by the so far existing evidence. To date, only a few examples of ancient genomes related to modern TPA and TPE have been published from European contexts^11,19,20^. The genomic evidence of TEN from Scandinavia, presented here, demonstrates that all modern-day subspecies were already present in Europe by the early modern era. Furthermore, the bone lesions indicative of treponemal infection could be observed in association with this novel case of bejel (Fig. 1). The results suggest the course of disease in the absence of antibiotic treatment has remained relatively similar, at least considering the skeletal involvement in the advanced cases. However, the exact manifestations and virulence of the bacterial populations may have altered through time. With the high-coverage data presented here from the early modern period, it becomes possible to tackle some of the genomic comparisons that illuminate the evolutionary events between the archaic ancestors and the present-day diversity circulating worldwide.

Recombination is known to play an important role in the evolution of *T. pallidum*^20,31,62,64^. Although the exact mechanism of recombination in *T. pallidum* remains poorly understood, coinfection and recombination between genetically distinct strains have been recently documented within a single host^33^. The geographical overlap of different subspecies in the past may therefore have provided opportunities for recombination events. Moreover, evidence of recombination events involving all three *T. pallidum* subspecies has been found in both modern and ancient genomes^11,20,62^. Before excluding recombinant genes, the new genome VFK1 clustered specifically with the bejel genomes BosniaA and IraqB. However, after the exclusion of previously identified recombinant and hypervariable regions, the phylogenetic placement of VFK1 to a basal position to all modern TEN genomes (Fig. 2B). Consistent with previous findings, these results suggest that recombination may have had an important role in the evolution and diversification of TEN. With TEN genome in this study originating in Trondheim, Norway, and other subspecies found from geographically close historical sites (yaws and syphilis from Turku and Porvoo in Finland, respectively, and a syphilis case from Tartu in Estonia) we can locate one possible nexus for the co-circulation of all three T. pallidum subspecies, suggesting that opportunities for inter-subspecies recombination existed in the past^11^.

In addition to the phylogenetic analyses, we explored the genetic diversity of *T. pallidum* through SNP comparisons within and between subspecies. Although TEN exhibited the lowest number of SNPs among the three *T. pallidum* subspecies, differences in sample size and the proportion of missing data make it difficult to determine whether this reflects low genetic diversity within TEN. However, the proportional decrease in the number of SNPs after excluding previously identified recombinant and hypervariable genes was greater within TEN than within TPA or TPE. Similarly, the greatest proportional decrease in SNP differences between subspecies was found between TEN and TPE, suggesting that recombination may have played an important role in both the diversification of TEN and its genetic differentiation from TPE, although the limited sample size and geographical representation of TEN genomes may algo partly account for these patterns. Moreover, SNP comparisons among the three *T. pallidum* subspecies and the ancient American genomes^44^ further suggest that treponemal diversity was considerably greater in the past than that observed today, reinforcing the importance of recovering additional ancient genomes to better understand the evolutionary history of *T. pallidum*.

Focusing on the genetic diversity within TEN, it is noteworthy that DFU001, recovered from pre-Columbian Argentina and dated to the 13th century^44^, differed from VFK1 by only 108 SNPs, falling within the range of SNP differences observed between VFK1 and modern TEN strains (44–338 SNPs). DFU001 was genetically closer to VFK1 than to any of the modern TEN genomes analysed, even after excluding positions with missing data and the previously identified recombinant and hypervariable regions. Given their basal phylogenetic positions relative to modern TEN strains, this similarity may partly reflect the presence of ancestral alleles in both ancient genomes. Moreover, DFU001 and VFK1 also carried SNPs absent in any of the modern TEN genomes analysed, suggesting that some of the historical genetic diversity within TEN is not represented in currently available modern genomes. Nevertheless, in the particular case of VFK1, most of the SNPs identified relative to the reference (BosniaA) were shared with other TEN genomes, indicating that part of the genetic variation observed in modern TEN strains was already present in the 16-17th century. Two SNPs, located in *tp0488* and *tp0886* genes, were unique to VFK1 among the genomes analysed, while a third SNP in *tp0968* was potentially unique due to missing nucleotide data in DFU001. Interestingly, two of these genes (*tp0488* and *tp0968*) have previously been identified as recombinant. Although the evolutionary and functional significance of these variants remains unclear, our findings emphasise the importance of studying both ancient and modern genomes to better understand the genetic diversity and evolution of TEN, which remains the least well-characterised of the three *T. pallidum* subspecies.

## Conclusions and implications

The historical genome here studied dates clearly after the American contact, and falls in a basal position for the modern bejel lineages globally, although the Old World strains BosniaA and IraqB resemble it more closely than the Japanese and Cuban strains that seem to have diverged further and formed their own groups more recently. The observed phylogeny reveals the presence of possible ancestors of bejel in the Americas, but alternative locations for the evolution of present and recent bejel strains cannot be excluded. In the coming years, as more ancient *T. pallidum* genomes are reconstructed, an increasingly complete view of the treponemal evolution will appear. Perhaps the Old World did not give rise to the epidemic venereal syphilis that gained notoriety at the end of the 15th century, but still played an essential role in its most virulent manifestations. Historical Europe appears to have been an early melting pot for various strains of treponemes coinciding and recombining, including, but not limited to, all of the presently known subspecies. Ancient DNA has the potential to reveal intermediate forms that link together past and present strains, and to tangibly place their adaptations in time and place. Future research on such missing links in the treponemal family tree may finally explain the emergence of the more virulent strains, whether regarding the continent-wide syphilis epidemic, or the local outbreaks of endemic treponematoses. With a closer look at the characteristics and commonalities between the causative agents, we stand a chance to discover the epidemiological and environmental conditions that cause these diseases to oscillate between the chronic, long-term illnesses known today, and the sudden, devastating afflictions reported in the past.

## Acknowledgements

We wish to acknowledge Novogene Europe: Sequencing & Multi-omics Services for sequencing the shotgun-data in this study, and Functional Genomics Center Zurich (FGCZ) for the sequencing of the target-enrichment libraries. We thank the NTNU University Museum for collaboration and for providing us with the archaeological sample addressed in this study. We also extend our thanks to Bente Philippsen at the National Laboratory for Age Determination, NTNU University Museum in Trondheim, Norway, for performing the radiocarbon dating on the sample VFK1.

## Ethics and consent

Permission to sample and analyse the archaeological human remains was granted by NTNU University Museum and the Norwegian National Committee for Research Ethics on Human Remains (case ID:2019/234). Informed consent was not applicable to this study.

## Author contributions

**Conceptualization: KM, VJS, ÅJV**

**Analysis and data curation: MPD, ÅJV**

**Funding acquisition: VJS, MTPG, SDD, AC**

**Investigation: KM, MPD**

**Project administration and supervision: KM, VJS**

**Resources: MTPG, SDD, AC**

**Archaeological contextualization: AC, SDD**

**Paleopathological analysis: SDD**

**Visualisation: MPD, KM**

**Writing – original draft: KM, MPD**

**Writing – review & editing: ÅJV, VJS, MTPG, SDD, AC, FGC, NA**

## Data availability

All new data generated in this study are publicly available in the European Nucleotide Archive (ENA) under accession number PRJEB132093. All supplementary information and associated files are available in the Supplementary Data.

