## Supplementary Data for "A high-coverage *Treponema pallidum* genome from 17th century Norway reveals the first case of bejel in historical Europe"

*corresponding authors: Marta Pla-Díaz (marta.pla-diaz@unibas.ch), Verena J. Schuenemann (verena.schuenemann@unibas.ch), Kerttu Majander (kerttu.majander@unibas.ch)


#### Table of Contents


**Supplementary Text** ... **1**
**Supplementary Figures** ... **5**
**Supplementary Tables** ... **8**
**Supplementary Data References** ... **10**

### Supplementary Text

#### Supplementary Text S1. Detailed Methodology

##### Archaeological information

The cemetery of Vår Frue Kirke resides in Trondheim, Norway. The first, wooden church was built in the late 12th century, and multiple excavations have revealed remnants of buildings and structures from approximately the 14th century on, associated with at least two of several city fires, one in 1598 and a later one in 1681, which left only the walls of the church standing. There have been several archaeological excavations surrounding the church and its historical cemetery, in 1928, 1941, 1977, 1988 and 1995-1996. Part of the Vår Frue Kirke churchyard ceased to be used only after 1832. However, the remains of individual VFK1 (N-175036), along with several other skeletons, were discovered in the 1996 excavation of area 5G, which dates earlier, and was used for burials until a large city fire in 1681[1]. Furthermore, C14-dating places the individual between the mid-15th and 16th centuries.

##### Palaeopathological indication for *T. pallidum* and sampling

Documented osteological evidence recorded that the adult individual VFK1 had skeletal lesions consistent with prolonged *T. pallidum* infection, including lesions on the skull[1,2]. Recovering pathogen DNA, especially from adult individuals and tertiary cases of treponematoses, has proven difficult, likely due to the advanced lesions resulting from immune responses and local healing processes in the bone[3–6]. In contrast, an intact tooth may carry a greater bacterial load due to the constant blood flow through the pulp, and allow preservation due to its solid, dense structure that protects the DNA content from most contaminants in the environment. Here, a right mandibular third molar was selected from the individual VFK1, to test for the presence of *T. pallidum* DNA. The molar tooth was sectioned at the cementoenamel junction using a diamond blade, and 48 mg powder was drilled from inside the pulp chamber of the molar crown using a drill bit. The outer structure of the crown was kept intact for possible future morphological analyses. Radiocarbon dating was performed on 549 mg of the remaining section of the tooth root.

##### Age estimation for the individual VFK1

Individual VFK1 is considered most likely to date to the 17th century. Radiocarbon dating of the molar tooth sample from the individual, also used for the aDNA analyses, was performed at the National Laboratory for Age Determination, NTNU University Museum in Trondheim, Norway, following a previously published method[7]. The radiocarbon analysis returned a calibrated date range between 1450AD and 1620AD (95%), although the actual date is likely younger due to the marine reservoir effect. Additionally, the *terminus ante quem* for the burials in the section of the Vår Frue Kirke cemetery the individual was excavated from, dates to the great fire in Trondheim in 1681.

##### DNA extraction and initial library preparation

DNA extraction and single-stranded library preparation took place in the dedicated ancient DNA labs of the Centre for Geogenetics at Copenhagen University. DNA was extracted from the tooth powder following a modified version of Moreno-Mayar et al. 2018’s protocol[8], and purified following McColl *et al*. 2025[9]. A detailed description of the extraction protocol can be found in Supplementary Note 2 of Ferguson et al. 2026[10]. Single-stranded DNA libraries for Illumina sequencing were prepared from 15 µl of extract using the Santa Cruz Reaction (SCR) protocol described by Kapp *et al.* 2021[11]. The ssDNA library was quantified by qPCR using SYBR Green (Thermo Fischer; Catalog Id: A46109) and KAPA HiFi HotStart Uracil+ReadyMix (Roche; Catalog Id: 07959052001) to determine the optimal number of cycles for indexing amplification. Indexing was carried out according to Kircher et al. 2012[12]. using KAPA HiFi HotStart Uracil+ReadyMix. The indexed library was purified using SPRI beads and subsequently shotgun-sequenced with Illumina NovaSeq for ancient pathogen screening.

#### Pathogen Screening with MALT

The non-UDG treated shotgun sequenced DNA generated from the VFK1 library was screened for traces of ancient pathogen DNA using MALT. Raw FASTQ files were pre-processed using the nf-core/eager pipeline (v2.3.5)[13]. Poly-G tails were removed with fastp (v0.20.1)[14], followed by adapter trimming and merging of paired-end reads using AdapterRemoval (v2.3.1)[15]. The trimmed and merged FASTQ files were subsequently analysed using MALT (v0.4.1)[16] against a previously described custom reference genome database[17]. MALT was run in BlastN mode with SemiGlobal alignment, with the parameters --minPercentIdentity, --minSupport and --topPercent set to 95, 10 and 1, respectively. All other parameters were retained at their default settings. The RMA6 file was visually inspected using MEGAN6[18].

#### Library preparation from a ready-made extract and target enrichment for *T. pallidum*

For the species-specific target enrichment of *T. pallidum*, the remaining original bone extract of the sample was turned into two double-stranded, non-UDG-treated DNA libraries according to a protocol established for ancient DNA[19]. A library negative control was processed in parallel throughout the preparation. The DNA library preparation was conducted at the ancient-DNA clean room facility at the Institute of Evolutionary Medicine, University of Zürich.

Sample-specific barcodes (indexes) were added to both ends of the libraries[12]. The indexed libraries were amplified using 1x Herculase II buffer, 0.4 mM IS5 and 0.4 mM IS6 primers, Herculase II Fusion DNA Polymerase (Agilent Technologies), 0.25 mM dNTPs (100 mM; 25 mM each dNTP) and 5 ml indexed library as DNA template per reaction. Four reactions per library were prepared with a total amplification reaction volume 100ml. The following profile on thermal cycler was used: Initial denaturation for 2 min 95C for 5-18 cycles (depending on the template concentration post-indexing) denaturation for 30 s at 95C, 30 s annealing at 60C and a 30 s elongation at 72C, final elongation step 5 minutes at 72C. All four reactions were pooled together during purification with QIAGEN MinElute PCR purification kit. The final quantification was performed with TapeStation (Agilent technologies) with D1000 screen tape using an electronic ladder. The post-indexing processes took place at the University of Basel (Archaeological Sciences) laboratory.

Libraries were pooled together before undergoing a species-specific in-solution pathogen capture, using the Twist Custom Enrichment Panel for *Treponema pallidum,* following the Twist DNA Target Enrichment Standard Hybridization protocol on ancient DNA (www.twistsciences.com). To ensure maximal pathogen enrichment, capture protocol was conducted twice, with the product of the first capture round as template for the second. The final enriched library pool was diluted to a concentration of 10nmol/l and sequenced on an Illumina NextSeq2000 platform at the Institute of Evolutionary Medicine, University of Zürich ancient DNA laboratory and sequencing facility (FGCZ).

#### Genome reconstruction and phylogenetic analysis

Sequencing data from the two captured libraries generated for VFK1 were merged and processed using the nf-core/eager2 pipeline (v2.5.0)[20]. Following adapter removal and read merging, quality trimming was performed using a minimum Phred quality score of 30 while preserving the 5′ ends during quality trimming. One additional nucleotide was trimmed from each end of the merged reads. Reads were mapped against the *T. pallidum* subsp. *endemicum* BosniaA reference genome (NZ_CP007548.1) using BWA aln with a seed length of 32 (-l 32) and a mismatch parameter of 0.1 (-n 0.1). Reads shorter than 30 bp or with a mapping quality below 37 were discarded. PCR duplicates were removed, and genotyping was performed using GATK UnifiedGenotyper in EMIT_ALL_SITES mode. To obtain a final consensus genome sequence, the resulting VCF file was processed using MultiVCFAnalyzer (v0.85.2)[21] for SNP filtering and consensus genome reconstruction. Variant and non variant positions were retained when supported by a minimum genotyping quality of 37, a sequencing depth of at least 4×, and a minimum allele frequency of 90%. Positions not meeting these criteria were assigned as missing data (N). Additionally, the two known macrolide resistance-associated mutations (A2048G and A2059G) in the 23S rRNA genes were assessed by manual inspection of the BAM files prior to mapping quality filtering by IGV (v2.16.0).

In order to contextualize the newly reconstructed ancient genome VFK1, we used the genomic dataset published by Pla-Díaz et al. 2025[22], comprising 76 genomes representing the three subspecies of *T. pallidum* (53 from TPA, 21 from TPE and 2 from TEN), for which processing and filtering procedures are described in the original publication. To expand the genomic diversity represented within TEN, six additional genomes, two from Cuba (C77 and C279) and four from Japan (Japan320e, Japan322e, Japan326e and Japan346e) were included using their published genome assemblies, which were incorporated into the genomic alignment using MAFFT v7.467[23] (parameters: --adjustdirection --auto --fastaout --reorder). However, due to the use of different genomic references, regions with low coverage for some genomes, corresponding mostly to *tpr* and *arp* genes, were reviewed and manually aligned with Aliview version 1.25[24]. In addition, four ancient genomes published by Barquera et al. 2025[25], one belonging to a sister lineage of TEN, two to a sister lineage of TPA, and one to a sister lineage of the TPE/TEN clade, were reprocessed following the same pipeline and filtering criteria described above for VFK1. These four genomes, together with the newly reconstructed consensus sequence of VFK1, were incorporated into the final genomic dataset used for subsequent analyses. Details of all 87 genomes included in the comparative genomic dataset are provided in Supplementary Table S1.

To account for the potential impact of recombination on phylogenetic inference, all genes previously identified as recombinant and/or hypervariable by Pla-Díaz et al 2025[22] were excluded from the genomic alignment. Additionally, the 16S and 23S rRNA genes were excluded due to their repetitive and highly conserved nature, which can lead to ambiguous read mapping and potential spurious SNPs calls. Two SNP alignments were subsequently generated using SNP-sites (v2.5.1)[26]: one derived from the complete genomic alignment, comprising 4,565 SNPs, and another derived from the alignment after exclusion of previously identified recombinant and hypervariable genes and and the 16S and 23S rRNA genes[27], comprising 3,283 SNPs. The two resulting SNP alignments were used to infer maximum-likelihood phylogenetic trees using IQ-TREE 2 (v2.3.6)[28]. Both trees were reconstructed under the GTR+G+ASC, accounting for ascertainment bias, substitution model with 1,000 bootstrap replicates. The two genomic alignments were also used to calculate the number of SNPs within each subspecies and fixed differences between subspecies and ancient sister lineages, excluding missing data, ambiguous bases and alignment gaps. Pairwise SNP differences were calculated between VFK1 and the remaining TEN genomes. The genomic location of SNPs identified in VFK1 and across TEN genomes was also determined using the Bosnia A reference genome annotation to identify SNPs in genic and intergenic regions, as well as those located in previously reported recombinant and virulence-associated genes [29].

#### Supplementary Text S2. Human mitochondrial DNA analysis

The raw sequencing data from VFK1 were processed using nf-core/eager v2.5.0 and mapped against the human mitochondrial reference genome (GRCh38) using the same mapping and filtering parameters as described for the treponemal genome. The resulting BAM file was analysed using Mixemt v0.1[30] with default parameters for mitochondrial haplogroup assignment. A total of 22,561 reads were assigned to haplogroup K1c2/K1c2a, with an estimated proportion of 100%.

K1c2 lineage is a typically European haplogroup, with modern distribution throughout central- and northern Europe and the British islands, likely connected to the Neolithic expansion of the early agriculturalists from the Near East. For the Scandinavian sample VFK1, this can be considered a local maternal lineage. Notably, the presence of this haplogroup in the data released earlier, presumably from Brazil, has led to a reassessment of the genomic composition of the high-coverage genome in the previous publication[31].

#### Supplementary Text S3. Genomic relationship between VFK1 and ZH1540

Previously produced sequencing data from the Scandinavian specimen investigated in this study were unknowingly included in the reconstruction of the high-coverage *T. pallidum* genome ZH1540 reported in Majander et al. 2024[31]. Further investigations revealed that two of the three sequencing libraries assigned to ZH1540 came from the VFK1 specimen, whereas the third was derived from the actual ancient Brazilian bone sample. This had resulted from a clerical misassignment of index combinations, leading to the inadvertent merging of sequencing data from two distinct sources. We have here produced novel target-enrichment based data for the sample VFK1 to amend for the previously erroneous context of this genome and to provide a valid genomic reconstruction of the historical bejel strain in question. Consequently, ZH1540 should no longer be considered a distinct *T. pallidum* genome, nor should the original sequencing libraries assigned to ZH1540 (PRJEB62647) be used in future studies. This ancient bejel strain should instead be represented solely by the data of the historical VFK1 genome reconstructed in this study (PRJEB132093).

### Supplementary Figures

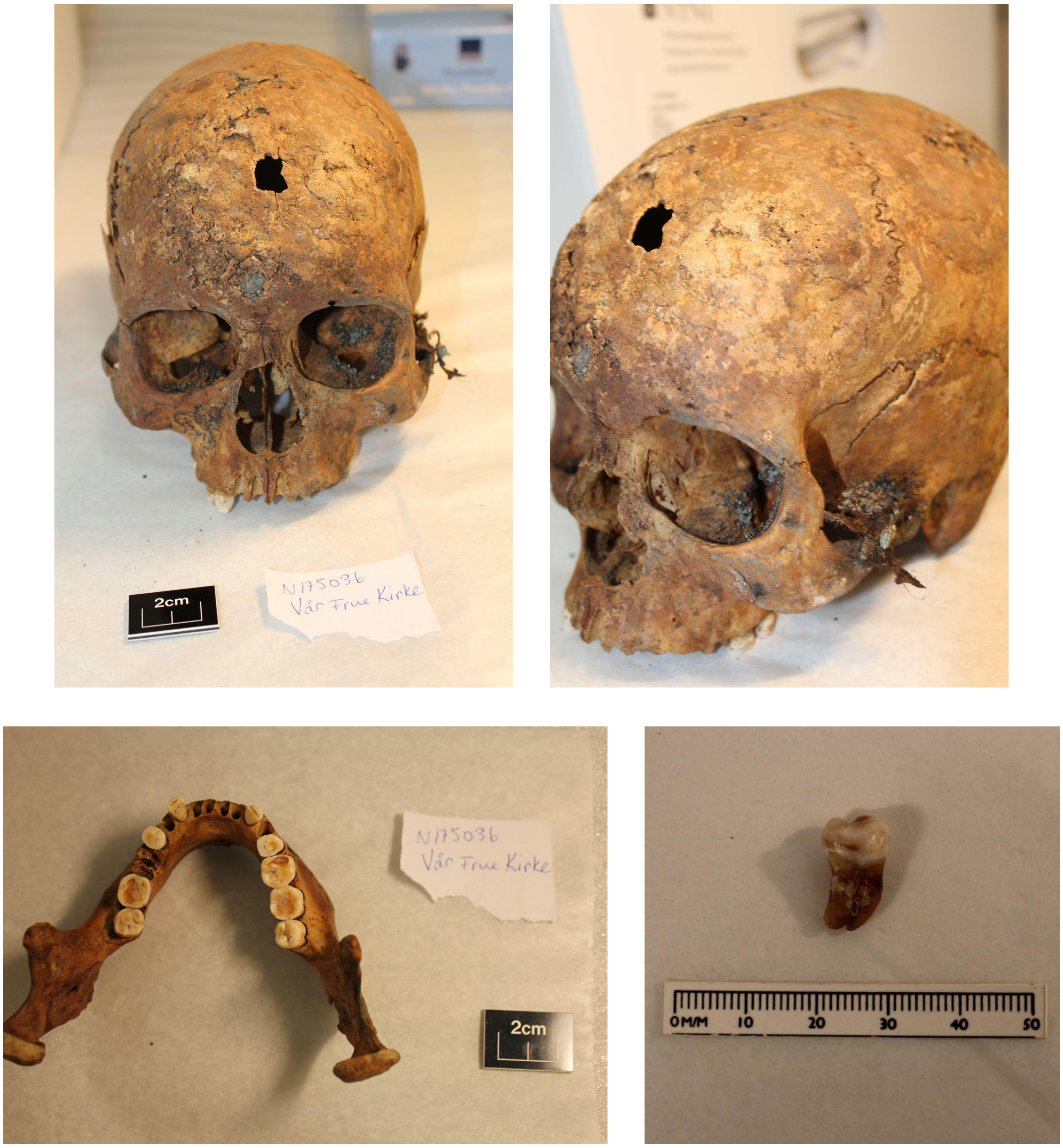



**Supplementary Fig. 1.** Cranial and dental remains of individual VFK1 (N-175036). Photographs of the isolated tooth, mandible, and frontal and oblique views of the skull, the latter showing osteological lesions consistent with treponemal infection. The individual was excavated in 1996 at the Vår Frue Kirke cemetery in Trondheim, Norway. Photo copyright: Åshild Vågene and NTNU University Museum.

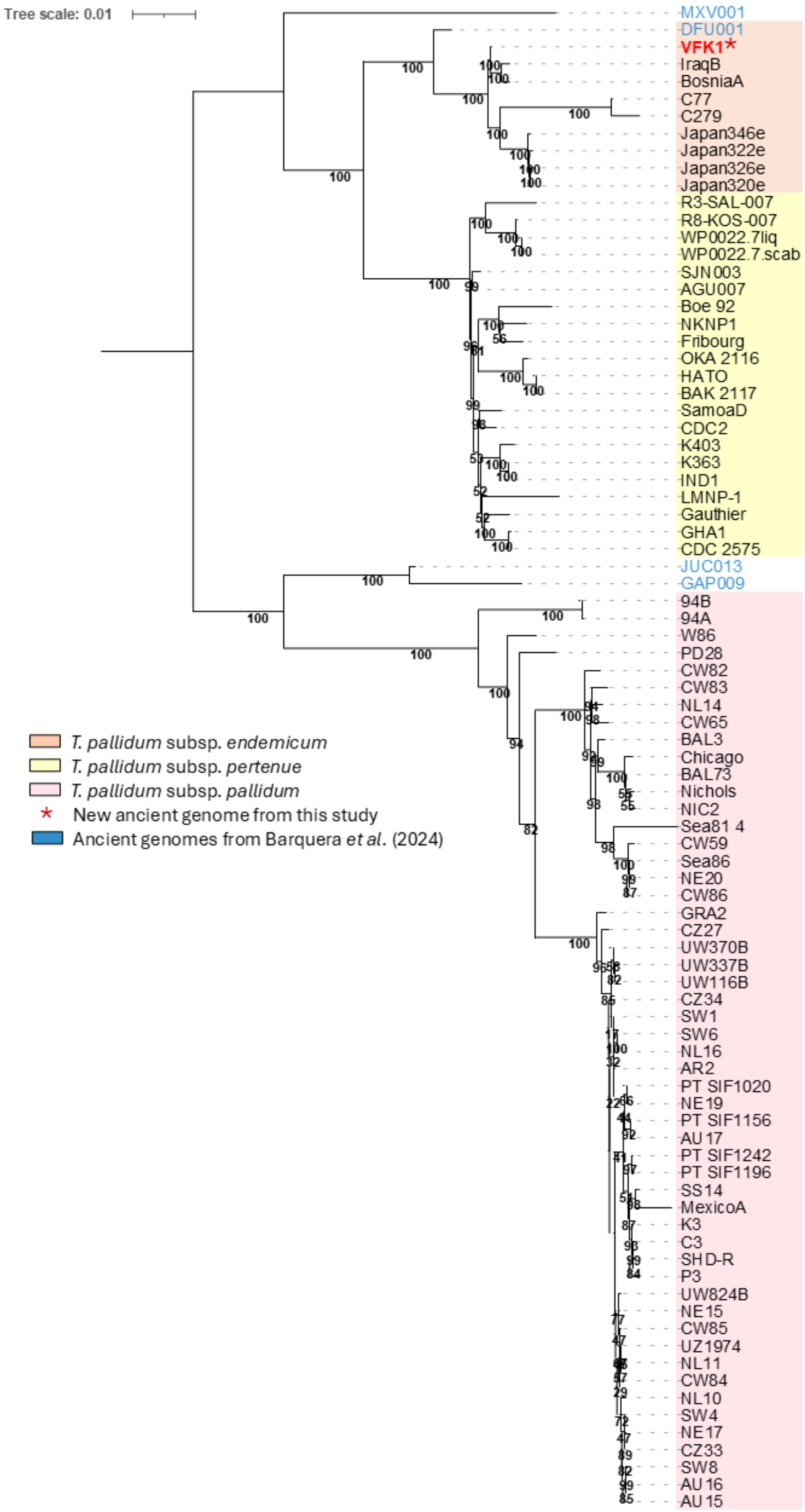


**Supplementary Fig. 2.** Maximum-likelihood phylogenetic tree inferred from the full SNP alignment comprising 4565 SNPs. The tree was reconstructed using the GTR+G+ASC substitution model with 1000 bootstrap replicates. The newly reconstructed ancient genome VFK1 is highlighted in red and marked with an asterisk, while the four ancient genomes published by Barquera et al. 2025 with sufficient sequencing coverage (DFU001, GAP009, JUC013 and MXV001) are labelled in blue. Bootstrap support values of 70% or higher are shown at the nodes.

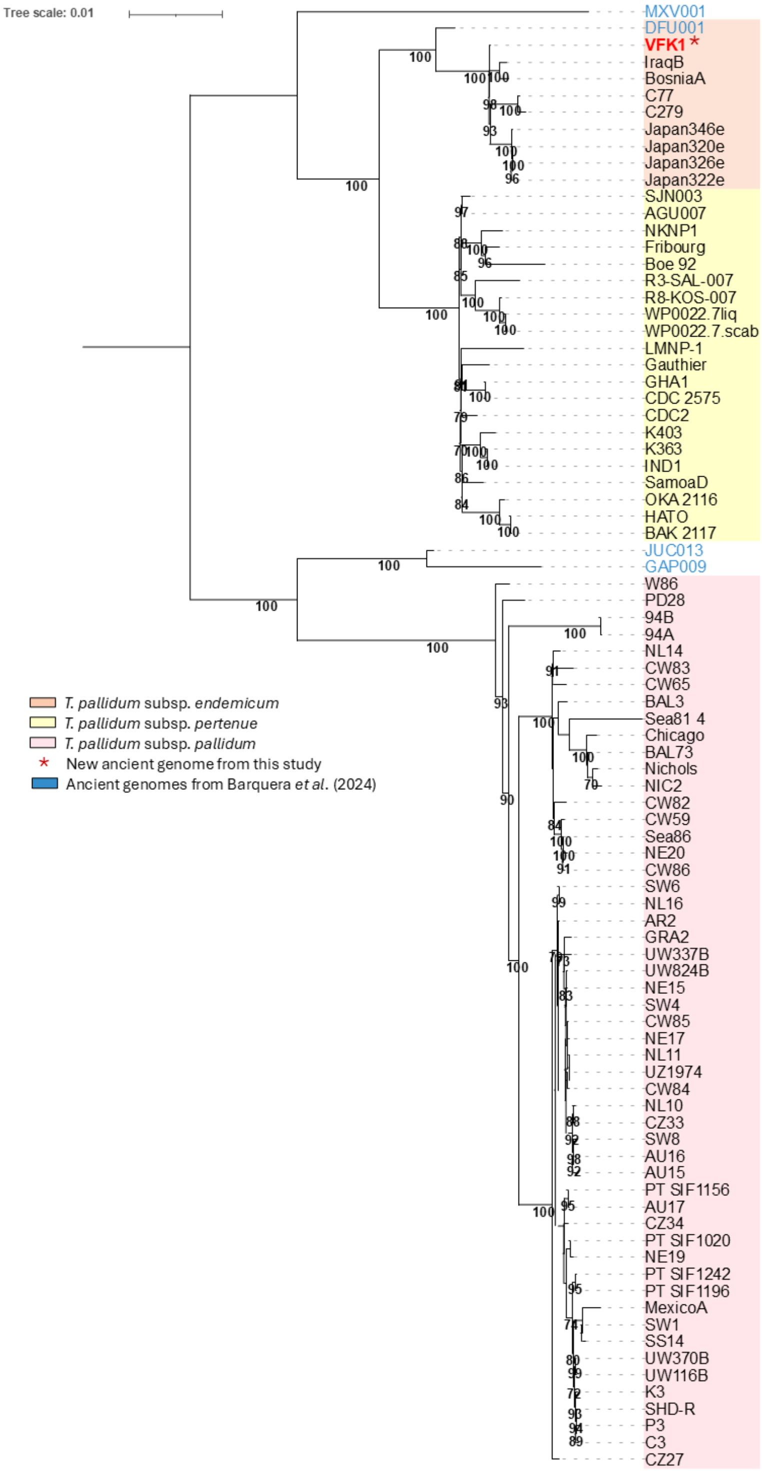


**Supplementary Fig. 3.** Maximum-likelihood phylogenetic tree inferred from the SNP alignment after exclusion of recombinant and hypervariable genes, as well as the *16S* and *23S* rRNA genes, comprising 3283 SNPs. The tree was reconstructed using the GTR+G+ASC substitution model with 1000 bootstrap replicates. The newly reconstructed ancient genome VFK1 is highlighted in red and marked with an asterisk,while the four ancient genomes published by Barquera et al. 2025 with sufficient sequencing coverage (DFU001, GAP009, JUC013 and MXV001) are labelled in blue. Bootstrap support values of 70% or higher are shown at the nodes.

### Supplementary Tables

**Supplementary Table S1.** Radiocarbon dating analysis for the sample VFK1. 14C-dating analysis (TRa-20050) conducted for age estimation for the individual VFK1 from a molar root (549mg), at the National Laboratory for Age Determination, NTNU University Museum in Trondheim, Norway.

| **Sample Name** | **VFK1** |
| --- | --- |
| **Fraction** | collagen |
| **14C content (pMC)** | 95.94 ± 0.18 |
| **14C Age (rounded)** | 335 ± 15 |
| **d13C (from AMS system)** | -19.0 ± 0.4 ‰ |
| **Calibrated Age Ranges** | **68.3% probability**<br>1506AD (17.9%) 1527AD<br>1555AD (36.6%) 1595AD<br>1617AD (13.8%) 1633AD<br>**95.4% probability**<br>1490AD (95.4%) 1637AD |
| **% C** | 42.5 |
| **mgC** | 1.53 |
| **C content % by weight** | 42 |
| **N Content % by weight** | 16 |
| **C:N ratio by weight** | 2.7 |
| **14C Age (not rounded)** | 333 +16/-16 BP |

**Supplementary Table S2.** Details of the genomes included in the comparative genomic dataset.

**Supplementary Table S3.** Sequencing, mapping and genome coverage statistics for VFK1 from nf-core/eager2 pipeline (v2.5.0)

**Supplementary Table S4.** Number of SNPs identified within each *T. pallidum* subspecies, before and after the exclusion of previously identified recombinant genes, hypervariable regions and 16S and 23S rRNA genes. The three ancient genomes published by Barquera et al. 2025 (GAP009, JUC013 and MXV001) were excluded from this analysis because they represent distinct sister lineages to the different *T. pallidum* subspecies, each represented by a single genome, and therefore genetic variation within these lineages could not be assessed.

| Subspecies | Number of genomes | SNPs (full alignment) | SNPs (filtered alignment) |
| --- | --- | --- | --- |
| **TPA** | 53 | 1258 | 781 |
| **TPE** | 21 | 1051 | 741 |
| **TEN** | 10 | 619 | 240 |
| **Total** | 84 | 2928 | 1762 |

**Supplementary Table S5.** Distribution of the 46 SNPs identified in VFK1 relative to the BosniaA reference genome among the ten TEN genomes analysed in this study. SNP positions are reported according to both the BosniaA reference genome and the multiple sequence alignment. Gene annotations are based on the Bosnia A reference genome. Previously reported recombinant and virulence-associated genes are indicated together with their corresponding bibliographic references. Alleles were classified as potentially unique to VFK1 when missing data prevented a complete comparison across all TEN genomes. N indicates missing nucleotide data. * indicate genomes obtained through de novo assembly.

**Supplementary Table S6.** SNPs between each TEN genome and BosniaA and VFK1 genomes.

| Strain | Number of Ns | Missing data (%) | SNPs vs BosniaA | SNPs vs VFK1 |
| --- | --- | --- | --- | --- |
| BosniaA | 178 | 0.02 | 0 | 46 |
| VFK1 | 30018 | 2.64 | 46 | 0 |
| DFU001 | 167625 | 14.73 | 143 | 108 |
| IraqB | 232 | 0.02 | 40 | 44 |
| C77 | 208314 | 18.31 | 71 | 44 |
| C279 | 217 | 0.02 | 388 | 338 |
| Japan346e | 201 | 0.02 | 139 | 95 |
| Japan322e | 1053 | 0.09 | 137 | 92 |
| Japan326e | 651 | 0.06 | 147 | 103 |
| Japan320e | 294 | 0.03 | 130 | 87 |

**Supplementary Table S7.** Distribution and genomic annotation of the 619 SNPs identified among the 10 TEN genomes analysed in this study. SNP positions are reported according to both the Bosnia A reference genome and the multiple sequence alignment. Gene annotations are based on the Bosnia A reference genome. Previously reported recombinant and virulence-associated genes are indicated together with their corresponding references. N indicates missing nucleotide data, and a dash (–) indicates an alignment gap. * indicate genomes obtained through de novo assembly.

### Supplementary Data References


1. Booth, A. H. *Arkeologisk Rapport -Kongens Gt. På Strekningen, Kjøpmannsgt.-Nordre Gt*. (1996).
2. Reed, I., Kockum, J., Hughes, K. & Sandvik, P. Utgravningene ved vestfronten av Nidaros domkirke: Del 1. *Norsk institutt for kulturminneforskning* **55**, (1997).
3. von Hunnius, T. E., Yang, D., Eng, B., Waye, J. S. & Saunders, S. R. Digging deeper into the limits of ancient DNA research on syphilis. *J. Archaeol. Sci.* **34**, 2091–2100 (2007).
4. Barnes, I. & Thomas, M. G. Evaluating bacterial pathogen DNA preservation in museum osteological collections. *Proc. Biol. Sci.* **273**, 645–653 (2006).
5. Bouwman, A. S. & Brown, T. A. The limits of biomolecular palaeopathology: ancient DNA cannot be used to study venereal syphilis. *J. Archaeol. Sci.* **32**, 703–713 (2005).
6. Baker, B. J. *et al.* Advancing the understanding of treponemal disease in the past and present. *Am. J. Phys. Anthropol.* **171 Suppl 70**, 5–41 (2020).
7. Liu, X. *et al.* Genomic impact of the second plague pandemic on three human populations. *bioRxiv* (2026) doi:10.64898/2026.06.29.730585.
8. Moreno-Mayar, J. V. *et al.* Terminal Pleistocene Alaskan genome reveals first founding population of Native Americans. *Nature* **553**, 203–207 (2018).
9. McColl, H. *et al.* Steppe ancestry in western Eurasia and the spread of the Germanic languages. *bioRxiv* (2024) doi:10.1101/2024.03.13.584607.
10. Ferguson, C. R. *et al.* The genomic landscape of post-Black Death epidemics in northern Europe and the Caucasus. *bioRxiv* (2026) doi:10.64898/2026.08.25.746822.
11. Kapp, J. D., Green, R. E. & Shapiro, B. A fast and efficient single-stranded genomic library preparation method optimized for ancient DNA. *J. Hered.* **112**, 241–249 (2021).
12. Kircher, M., Sawyer, S. & Meyer, M. Double indexing overcomes inaccuracies in multiplex sequencing on the Illumina platform. *Nucleic Acids Res.* **40**, e3 (2012).
13. Fellows Yates, J. A. *et al.* Reproducible, portable, and efficient ancient genome reconstruction with nf-core/eager. *PeerJ* **9**, e10947 (2021).
14. Chen, S., Zhou, Y., Chen, Y. & Gu, J. fastp: an ultra-fast all-in-one FASTQ preprocessor. *Bioinformatics* **34**, i884–i890 (2018).
